# Learning conformation-sensitive MSA representations for protein ensemble prediction

**DOI:** 10.64898/2026.12.24.776697

**Authors:** Junjie Zhang, Enming Xing, Xiaolin Cheng

## Abstract

Protein structure predictors typically favor one or a few conformations, limiting their ability to capture functionally relevant alternative states. Subsampling multiple sequence alignments (MSAs) can diversify AlphaFold2 predictions, but the number of possible subMSAs makes exhaustive evaluation infeasible. Here we introduce MSACLR, a contrastive learning framework that learns representations of MSA variation associated with protein conformational differences. MSACLR combines structure-aware pretraining on the AlphaFold Protein Structure Database with conformation-specific fine-tuning on subMSAs labelled by clusters of their AlphaFold-predicted structures. The learned embedding distinguishes subMSAs associated with distinct predicted conformations and guides MSA sampling. Across 29 proteins with experimentally resolved alternative conformations, MAP-Elites search guided by this embedding generated ensembles with broader structural coverage and higher structural quality scores than AF-Cluster, random MSA subsampling and BioEmu. These findings support using learned MSA representations to explore conformational space, although the physical populations and thermodynamic relevance of the predicted states remain unresolved.

---

Proteins function as dynamic ensembles rather than as single static structures. Alternative conformations mediate ligand binding, catalysis, allostery and molecular recognition, while low-population or metastable states can expose cryptic pockets with therapeutic potential. Predicting these states from sequence is therefore central to understanding biological mechanisms and developing structure-based strategies for dynamic therapeutic [1–3]. Recent advances in AI-based structure prediction, including AlphaFold [4], RoseTTAFold [5], OpenFold [6] and ESMFold [7], have transformed protein structure modelling. However, most prediction workflows typically favor a dominant conformation and do not systematically capture the range of states accessible to a protein. This limitation motivates a shift from the conventional sequence-to-structure prediction towards sequence-to-ensemble modeling.

Existing approaches address this limitation from complementary directions. Molecular dynamics and enhanced sampling methods provide physically grounded routes to conformational exploration [8–11], but sampling rare events and slow transitions can require substantial computational resources. Generative models [12–17], including diffusion- and flow-based approaches, can efficiently produce diverse conformations, although establishing their physical plausibility and thermodynamic interpretation remains an important validation challenge. In parallel, AlphaFold-based strategies [18–22] exploit the sensitivity of structure prediction to input features, templates and multiple sequence alignments (MSAs) to access alternative conformations. These strategies can broaden structural sampling, but generally lack an explicit representation linking input perturbations to the conformational differences they induce. Consequently, exploration can be redundant or concentrated within a limited region of predicted conformational space.

MSA manipulation provides a particularly useful route to investigating this relationship. Different subsets of homologous sequences can contain distinct patterns of sequence conservation and residue covariation, altering the evolutionary information supplied to a structure predictor. Subsampled MSAs (subMSAs) can therefore serve as sequence-derived probes of alternative structural predictions. Random subsampling [23] and sequence clustering [24] explore this variability through predefined sampling or grouping rules. Sequence purification, as implemented in AF-ClaSeq [25], instead seeks to enrich evolutionary signals associated with particular conformational states. Although these approaches differ in their objectives and selection procedures, the combinatorial space of possible subMSAs poses a shared challenge for systematic exploration. A learned representation that distinguishes structurally informative variation from redundant changes in MSA composition could help guide this search.

Here we introduce MSACLR, a contrastive learning framework that learns subMSA representations associated with protein conformational differences. The framework learns a representation that places subMSAs associated with similar structural states close together in the embedding space and separates those associated with distinct conformations (Figure 1a). To combine learning across diverse protein families with discrimination among conformations of individual proteins, MSACLR uses a two-stage training strategy. First, structure-aware pretraining on structural clusters from the AlphaFold Protein Structure Database [26] establishes MSA representations using large-scale predicted structural data. Second, conformation-specific fine-tuning uses a dataset constructed by sampling subMSAs, predicting their structures with ColabFold [27] and clustering the resulting models. These structure-derived cluster labels supervise contrastive learning, adapting the representation to distinguish subMSAs associated with different predicted conformational states.

We couple this representation with MAP-Elites [28], a quality-diversity search algorithm, to guide exploration of subMSA space. Candidate subMSAs are generated, embedded using MSACLR and assigned to niches defined within the learned representation. Within each niche, candidates compete according to their effective number of sequences, *N*_eff_, a measure of MSA sequence diversity used here as a proxy for evolutionary information content [29, 30]. This design allows MAP-Elites to balance two objectives: exploring diverse regions of the learned MSACLR space while selecting higher-*N*_eff_ subMSAs that remain sequence-rich enough for reliable structure prediction. Selected subMSAs are subsequently submitted to ColabFold to generate structural ensembles.

We evaluate the pipeline on 29 proteins with experimentally resolved alternative conformations, comparing structural diversity, recovery of experimental states and structural quality against AF-Cluster [24], random MSA subsampling [23] and BioEmu [13]. We show that MSACLR distinguishes subMSAs associated with distinct predicted conformations and that embedding-guided search produces ensembles with broader coverage in the evaluated structural projection while maintaining structural quality under the applied geometric filters. Together, these results establish a framework for using learned MSA representations to guide conformational exploration, while leaving the equilibrium populations and thermodynamic relevance of the predicted states unresolved.

## 1 Results

### 1.1 MSACLR learns structure- and conformation-aware MSA representations through two-stage contrastive learning

MSACLR uses two-stage contrastive learning to associate MSA variation with protein structural variation (Figure 1). Stage 1 learns structure-aware MSA representations across protein families, whereas Stage 2 adapts these representations to distinguish subMSAs associated with different predicted conformations of the same protein.

**Fig. 1.**
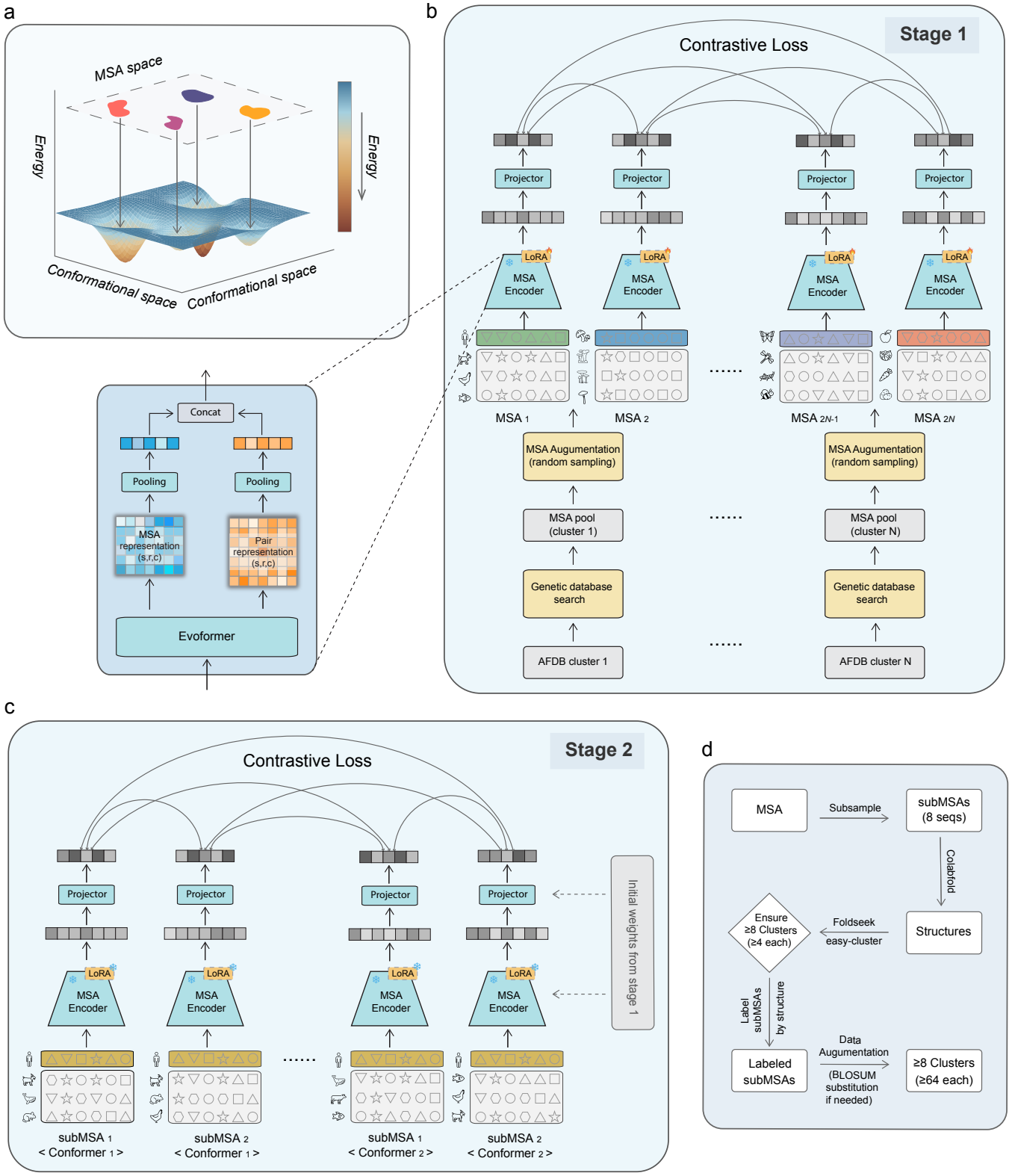
MSACLR maps MSA variation onto protein conformational space through two-stage contrastive learning. **a**, Conceptual objective of MSACLR. The learned embedding space aligns MSA variation with conformational variation, such that MSAs associated with similar conformational states occupy nearby regions, whereas distinct states form separated basins. **b**, Stage 1 pretraining learns structure-aware MSA representations using structural clusters from the AlphaFold Database. MSAs sampled from proteins in the same structural cluster are treated as positive pairs, whereas those from different clusters are treated as negative pairs. Each MSA is encoded using a LoRA-adapted Evoformer module and projected into a contrastive latent space, where the training objective brings structurally related MSAs closer together while separating unrelated MSAs. **c**, Stage 2 fine-tuning adapts the pretrained representation to distinguish alternative conformations of the same protein. SubMSAs are labelled according to the structural clusters of their predicted models, enabling supervised contrastive learning across conformational states. **d**, Generation of the fine-tuning dataset. Full MSAs are subsampled to generate subMSAs, which are submitted to ColabFold for structure prediction. The resulting models are clustered according to structural similarity, and the cluster assignments are used as labels for fine-tuning the MSACLR embedding.

For Stage 1, we curated high-confidence structural clusters from the AlphaFold Protein Structure Database (AFDB) [26, 31] and constructed MSAs for proteins retained after quality filtering (Figure 1b). After MSA-level filtering, the pretraining set comprised 24,352 structural clusters and 118,387 proteins. MSAs from proteins within the same structural cluster were treated as positive pairs, whereas MSAs from different clusters served as in-batch negatives. A LoRA-adapted [32] Evoformer encoded each MSA, and its MSA and pair representations were pooled separately, concatenated and passed through a projection head to generate a 256-dimensional contrastive embedding (Figure 1b and Supplementary Algorithm 1). At each training step, we randomly sampled one positive pair from each of 512 distinct structural clusters and optimized a symmetric NT-Xent loss (*τ* = 0.07) with 1,022 in-batch negatives per anchor. Across 8,050 optimization steps, this yielded approximately 4.12 million positive pairs and 8.42 billion anchor–negative comparisons. The contrastive objective brought embeddings from the same structural cluster closer together while separating those from different clusters, thereby establishing fold-level structural organization without directly supervising alternative conformations within an individual protein.

Stage 2 introduced conformation-specific supervision (Figure 1c). We sampled subMSAs from full MSAs, predicted their structures with ColabFold and clustered the resulting models by structural similarity. Structural-cluster assignments were transferred to the corresponding subMSAs as labels for supervised contrastive fine-tuning. Within each protein, subMSAs assigned to the same structural cluster were treated as positives and those assigned to different clusters as negatives.

The Stage 2 dataset-generation workflow is summarized in Figure 1d. Starting from 3,056 proteins, we removed predictions with pLDDT < 70 and clustered the remaining structures using Foldseek [33]. Requiring at least eight structural clusters with at least four members per cluster yielded a fine-tuning dataset comprising 1,019 protein chains, 21,343 conformational clusters and 567,887 subMSAs. At each training step, we sampled eight distinct conformational clusters from the same protein and randomly selected four subMSAs from each cluster. For each original subMSA, we generated 15 additional variants through BLOSUM62-guided substitutions in the non-query sequences, yielding a global batch of 512 samples. Starting from the Stage 1 checkpoint, we fine-tuned the LoRA adapters using a supervised contrastive loss (*τ* = 0.07) with 63 positives and 448 negatives per anchor. Across 18,400 optimization steps, this yielded approximately 296.8 million positive pairs and 4.22 billion anchor–negative comparisons. This procedure adapted the pretrained representation from broad fold-level structural discrimination to within-protein separation of subMSAs associated with different predicted conformational states.

Together, the two stages organized subMSAs according to their associated structural predictions: subMSAs associated with similar conformations were expected to occupy nearby regions of the embedding, whereas those associated with distinct conformations were expected to separate (Figure 1b). This representation provides a low-cost surrogate for conformational ensemble generation by sampling conformationally distinct subMSAs before subjecting them to structure prediction.

### 1.2 Stage-wise training captures fold-level organization and within-protein conformational differences

We first examined whether Stage 1 embeddings captured structural relationships across proteins using the SCOPe benchmark [34] (Supplementary Figure 1a). The visualization included 15,174 proteins, of which the ten most represented folds accounted for 3,613 examples and the remaining folds for 11,561. Proteins from the major folds formed visually distinct regions in the pretrained MSACLR embedding, consistent with fold-associated information being encoded from MSAs.

We next compared pretrained MSACLR with the 6-billion-parameter single-sequence ESM-C model [7] on the same SCOPe subset (Supplementary Figure 1b,c). This comparison was restricted to the ten most represented folds within SCOPe classes. ESM-C embeddings showed substantial overlap among these folds, whereas MSACLR produced more clearly separated fold-associated clusters. This qualitative comparison suggests that MSAs provide richer structural signals than single sequences for fold-level organization in the pretrained representation, and that Stage 1 pretraining successfully learns a transferable MSA-structure representation.

We then asked whether Stage 2 embeddings could distinguish subMSAs associated with different predicted conformations of the same protein (Figure 2). Fine-tuned embeddings separated state-labelled subMSAs for representative proteins spanning three scales of motion: alternative local loop conformations in the small GTPase H-Ras (HRAS), domain-scale closure in adenylate kinase (AdK) and fold switching in the cyanobacterial clock protein KaiB. The clearest change from Stage 1 to Stage 2 was observed for AdK. SubMSAs associated with its open and closed states overlapped extensively in the Stage 1 projection and formed distinct groups in the Stage 2 projection. In the MSA Transformer projections, the two HRAS states showed some local mixing. For AdK and KaiB, subMSAs assigned to the same state were distributed across several small clusters in the MSA Transformer projections and formed more cohesive groups in the Stage 2 projections (Figure 2 and Supplementary Figure 2).

**Fig. 2.**
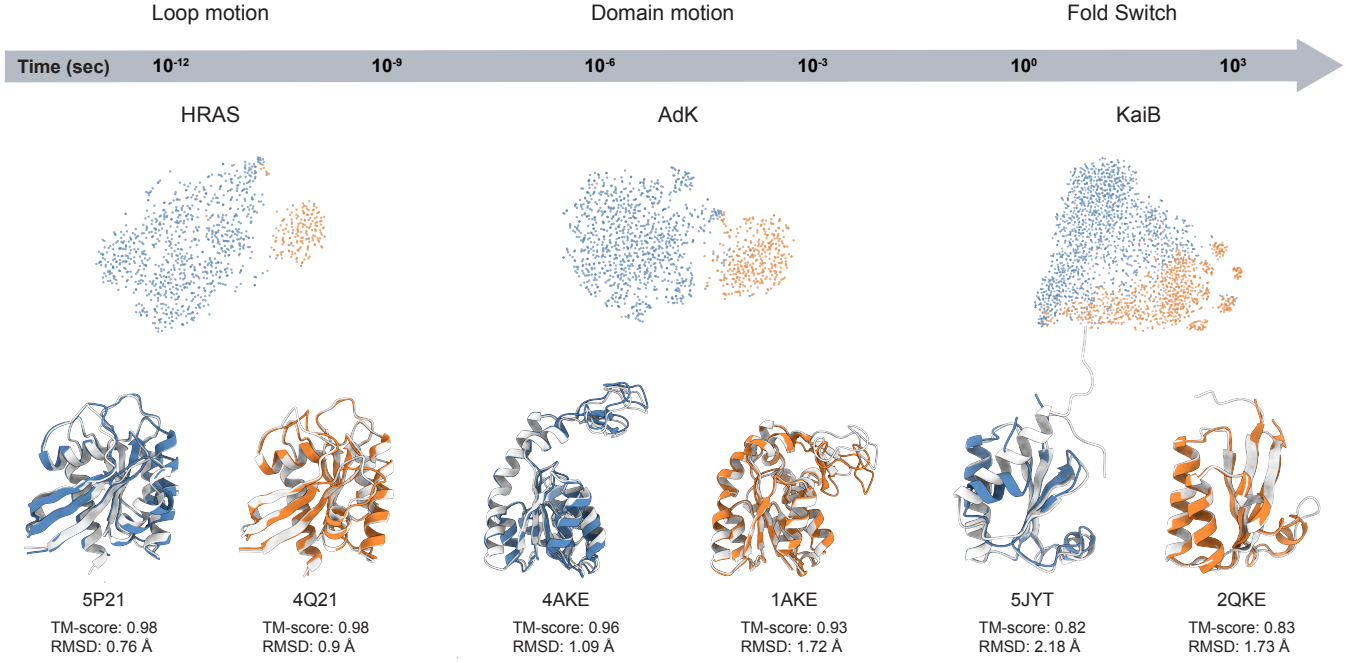
Fine-tuned MSACLR embeddings distinguish conformational states across multiple scales of protein motion. Fine-tuned MSACLR embeddings separate subMSAs associated with alternative local loop conformations in HRAS, domain closure in AdK, and fold switching in KaiB. Each point represents a subMSA, and colors denote predicted structural states. Representative predicted structures for each state are colored by state and shown below, with experimentally determined structures shown in grey. TM-scores and C*α* RMSDs are reported for each structural comparison. The separation of the embedding clusters demonstrates that MSACLR distinguishes conformational states spanning local rearrangements and large-scale structural transitions.

For each protein, representative predictions from the Stage 2 groups aligned closely with the corresponding experimental structures, as assessed by TM-scores [35] and C*α* RMSDs (Figure 2). Together with the SCOPe analysis, these results show that Stage 1 embeddings capture relationships among protein folds and that Stage 2 embeddings distinguish predicted conformations within individual proteins.

### 1.3 MSACLR-guided sampling broadens conformational coverage while preserving structural quality

We coupled MSACLR to an Evo module that uses MAP-Elites [28] to explore subMSA space (Figure 3 and Supplementary Algorithms 5 and 6). Candidate subMSAs were projected onto the first two principal components of their MSACLR embeddings and assigned to a 32 × 32 archive of 1,024 niches. Within each niche, the retained subMSA was selected according to effective sequence number (*N*_eff_), thereby combining exploration across the learned representation with selection for conformation-diverse MSAs.

**Fig. 3.**
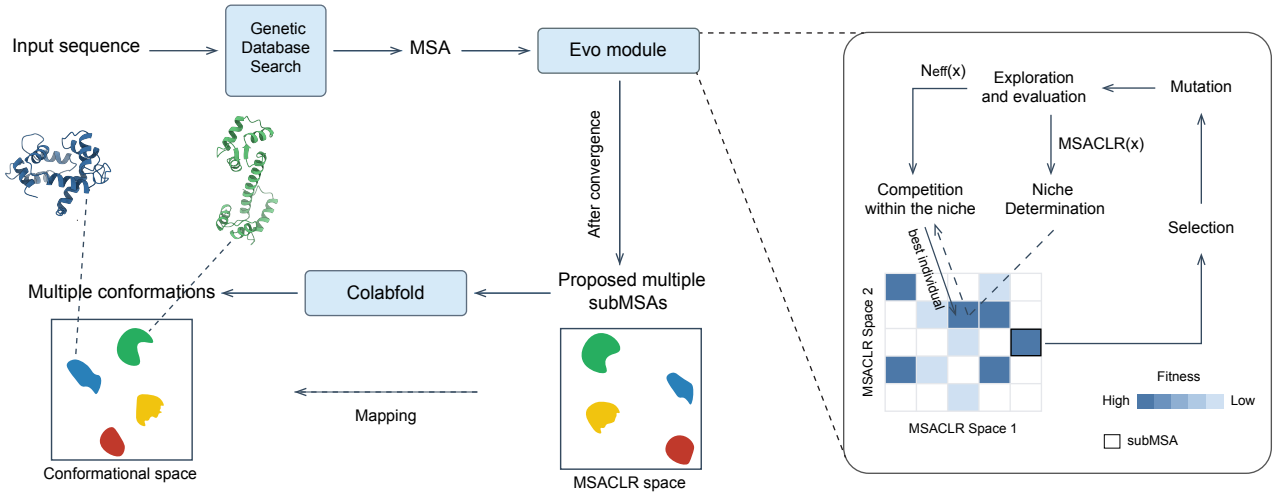
MAP-Elites sampling in MSACLR space guides conformational exploration. Starting from a full MSA generated for the input protein sequence, the Evo module creates candidate subMSAs and embeds them using MSACLR. The embedded candidates are assigned to niches in the learned representation space and selected within each niche on the basis of their effective sequence count (*N*_eff_). The selected subMSAs are then submitted to ColabFold for structure prediction.

In the representative calmodulin (CaM) run, archive coverage increased rapidly during early optimization and plateaued at 326 of 1,024 occupied niches (31.8%; Supplementary Figure 3a,c). Over the same trajectory, mean fitness improved from approximately −2.72 to −2.86 under the plotted convention (Supplementary Figure 3b). The final elites were distributed across the two-dimensional MSACLR projection and spanned a range of *N*_eff_-derived fitness values (Supplementary Figure 3d). These results establish that MAP-Elites explored multiple regions of the learned embedding; structural diversity was evaluated separately after predicting structures from the retained subMSAs.

We evaluated the pipeline on 29 proteins with experimentally resolved alternative conformations and compared it with AF-Cluster [24], random MSA subsampling [23] and BioEmu [13](Figure 4). The analysis addressed four distinct failure modes: confinement to a narrow structural region, generation of redundant structures, failure to recover experimental states despite apparent diversity, and generation of diverse but geometrically poor structures (Figure 4a). Accordingly, we assessed the number of Foldseek conformational clusters, recovery of experimental structures, occupancy of a shared per-target structural PCA grid and median pairwise TM-score between cluster representatives after Ramachandran Z-score filtering [36] (Figure 4b–e).

**Fig. 4.**
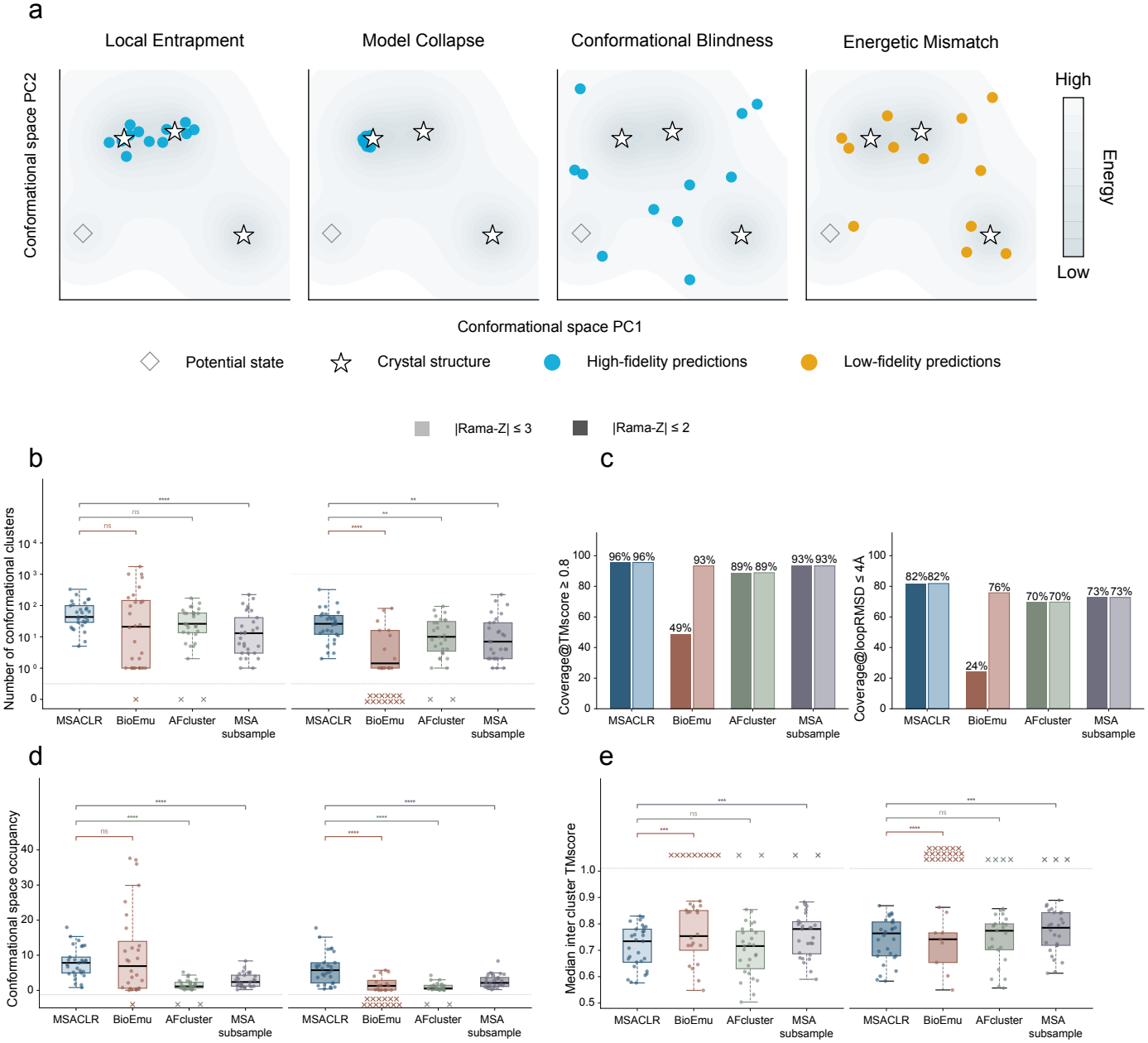
MSACLR improves conformational-space exploration while maintaining structural quality. **a**, Schematic illustrating four failure modes in conformational sampling: local entrapment, model collapse, conformational blindness and energetic mismatch. Diamonds represent accessible conformational regions, stars indicate experimentally determined structures, and coloured points represent sampled structures of varying fidelity. **b–e**, Comparison of conformational-sampling methods after filtering by Ramachandran Z-score. Results are stratified by structural-quality cutoff to assess performance under different geometric criteria. **b**, Number of valid conformational clusters. **c**, Conformational hit ratio for recovery of experimental states. **d**, Conformational space occupancy, reflecting the extent of exploration. **e**, Median inter-cluster structural distance, reflecting diversity among recovered clusters. Crosses indicate cases in which no valid structure or cluster met the relevant metric and quality cutoff. These results indicate that MSACLR increases conformational coverage and diversity without compromising structural quality.

Under the stringent ramaZ cutoff (|*Z*| ≤ 2), MSACLR recovered more conformational clusters than BioEmu (median paired difference, +21.7 clusters; MSACLR higher for 29/29 targets; Holm-corrected *P* = 7.7 × 10^−6^), AF-Cluster (+8; 22/29; *P* = 0.008) and MSA subsampling (+13; 23/29; *P* = 0.009) (Supplementary Table 8). At |*Z*| ≤ 3, the advantage remained significant over MSA subsampling (+33.7; 27/29; *P* = 9.5 × 10^−5^), whereas differences from BioEmu and AF-Cluster were not significant.

MSACLR also occupied a larger fraction of the shared 64 × 64 structural PCA grid at |*Z*| ≤ 2: the median paired occupancy differences were +4.88 percentage points relative to BioEmu (27/29 targets; *P* = 2.3 × 10^−5^), +4.93 percentage relative to AF-Cluster (28/29; *P* = 2.2 × 10^−8^) and +2.98 percentage relative to MSA subsampling (23/29; P = 3.6 × 10^−5^) (Supplementary Table 10). At |*Z*| ≤ 3, occupancy remained higher than AF-Cluster (+5.96 percentage points; 28/29; *P* = 6.3 × 10^−6^) and MSA subsampling (+4.59; 28/29; *P* = 2.1 × 10^−7^), but not BioEmu (+1.22; 16/29; *P* = 0.733).

The recovered clusters were also more structurally separated than those from BioEmu and MSA subsampling. At |*Z*| ≤ 2, the median pairwise inter-cluster TM-score was lower for MSACLR by 0.183 relative to BioEmu (26/29 targets; *P* = 1.9 × 10^−5^) and by 0.0385 relative to MSA subsampling (24/29; *P* = 2.5 × 10^−4^), whereas the difference from AF-Cluster was not significant (*P* = 0.393) (Supplementary Table 9). The same pattern held at |Z| ≤ 3, with significant differences from BioEmu (−0.150; *P* = 1.8×10^−4^) and MSA subsampling (−0.0533; *P* = 1.8 × 10^−4^), but not AF-Cluster (*P* = 0.369). Together, these paired analyses show that MSACLR generated more valid conformational clusters and achieved broader occupancy than the comparator methods under both relaxed and stringent Ramachandran Z-score cutoffs. It also produced fewer cases with no valid output, indicating that expanded coverage did not come from low-quality or invalid structures. These results show that MSACLR-guided MAP-Elites sampling improves conformational space exploration while preserving structural quality required for downstream ensemble analysis.

### 1.4 MSACLR recovers multiple experimental states and localized conformational changes

We first examined calmodulin, for which six experimental reference structures span a range of compact and more extended conformations. Predictions generated from MSACLR-selected subMSAs matched all six reference structures with high TM-scores and low C*α* RMSDs (Figure 5a). Pairwise C*α* RMSDs among the reference structures showed the extent of the structural variation captured by these alignments (Figure 5b).

**Fig. 5.**
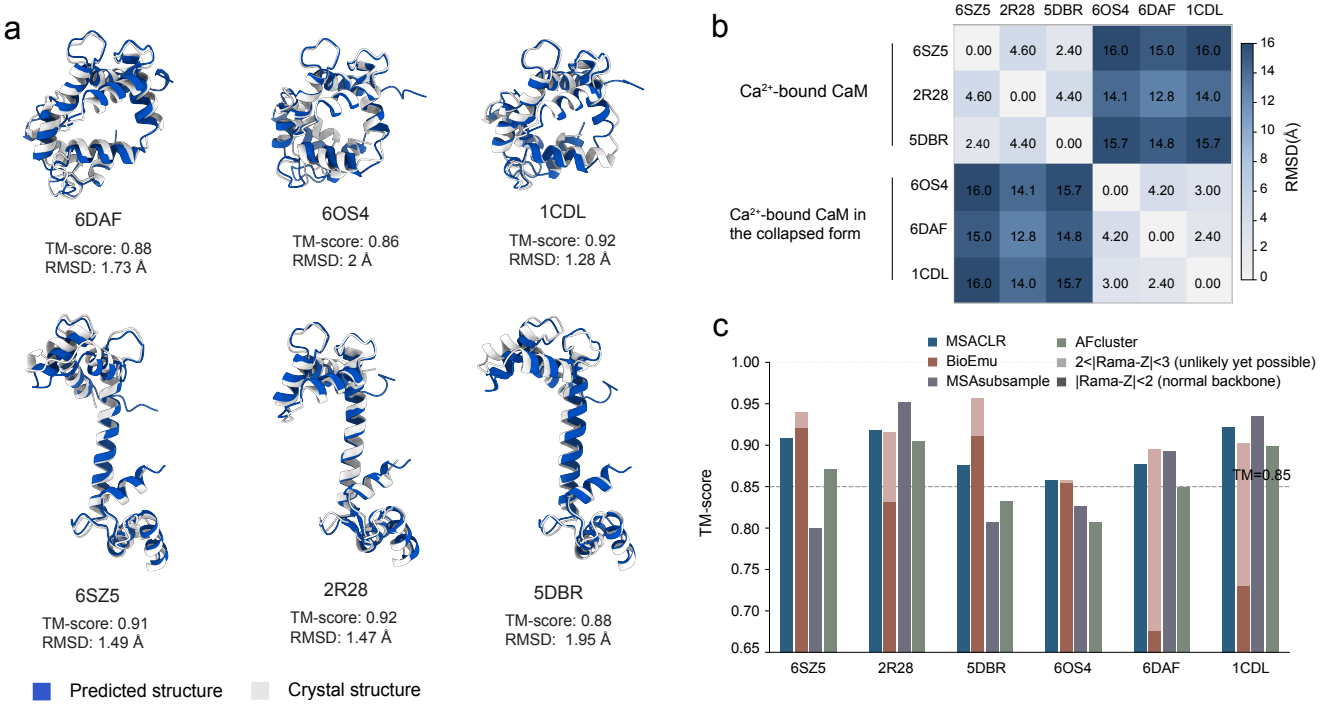
MSACLR recovers diverse calmodulin conformations while maintaining high structural quality. **a**, Structural alignments of experimentally determined calmodulin conformations and AlphaFold models predicted from MSACLR-generated subMSAs. Predicted structures are shown in blue and experimental structures in grey; TM-score and C*α* RMSD are reported for each comparison. **b**, Pairwise structural-distance matrix of the experimental structures, illustrating the conformational diversity of the reference states. **c**, Comparison of methods for recovering calmodulin conformations. Colors indicate different methods, the x axis shows the experimental reference structures, and the y axis reports the highest TM-score achieved by the models predicted using each method. Shading indicates the Ramachandran Z-score cutoff applied for structural-quality filtering, allowing comparisons under more stringent or relaxed criteria for valid predictions. MSACLR recovers multiple distinct experimental conformations while maintaining structural quality.

To compare MSACLR with the other methods, we identified, for each method and each reference structure, the highest TM-score among predictions that passed the corresponding Ramachandran Z-score filter (Figure 5c). MSACLR predictions that passed this filter matched references at both the compact and extended ends of the observed conformational range.

We also examined proteins whose conformational differences were concentrated in loops or other localized regions. For example, two crystal structures of Abelson tyrosine-protein kinase 1 (ABL1), PDB entries 1IEP and 2F4J, share a similar overall kinase fold but differ in the orientation of the activation loop (Figure 6). To assess how closely the predictions matched each reference structure at both scales, we calculated the global TM-score, global C*α* RMSD and local RMSD over the region of interest.

**Fig. 6.**
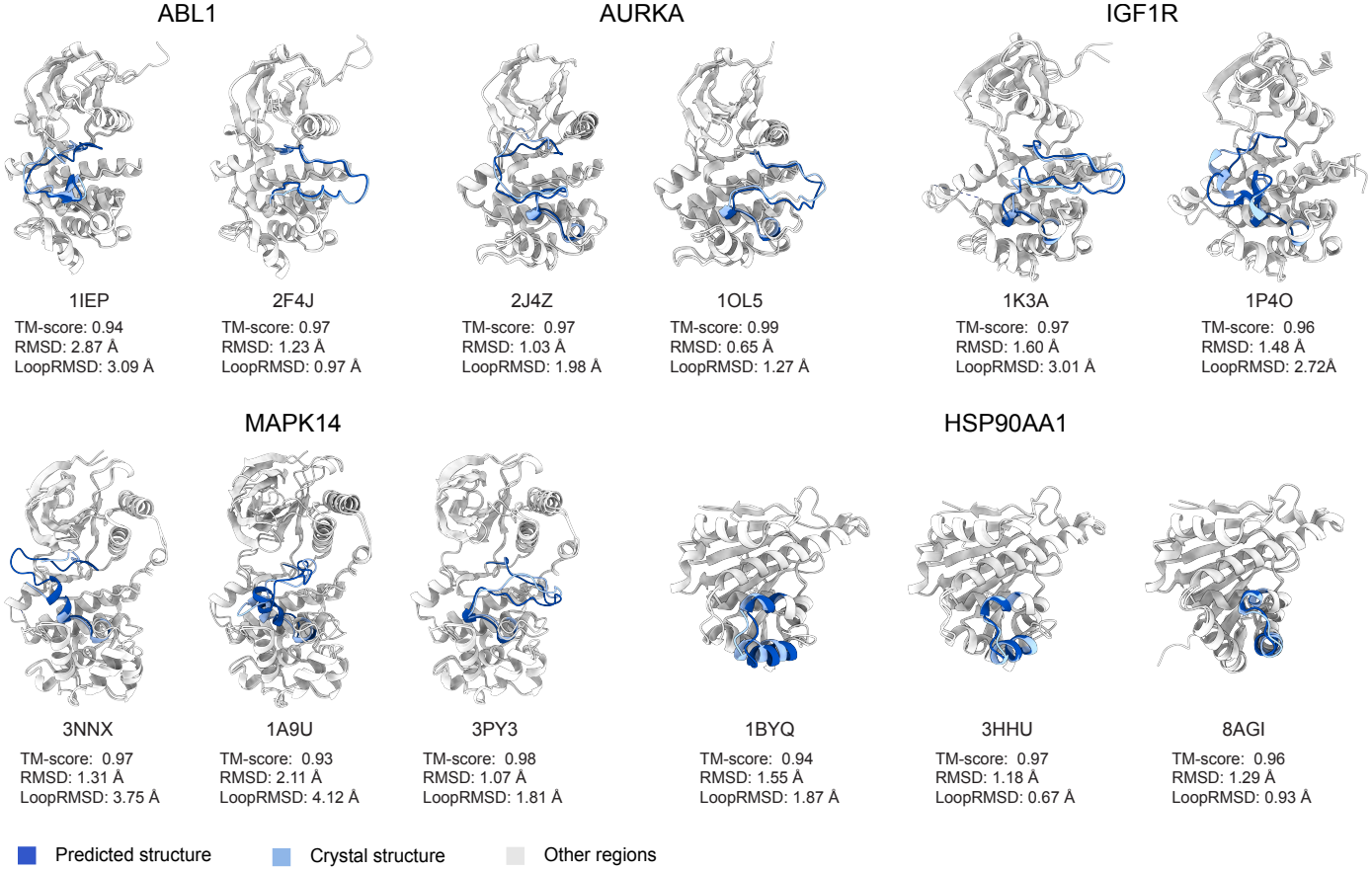
MSACLR captures challenging localized conformational changes. Structural comparisons for cases involving loop motions or other localized structural rearrangements. Regions of interest in AlphaFold models predicted from MSACLR-derived subMSAs are shown in dark blue, the corresponding regions in experimentally determined structures in light blue, and the remainder of each protein in grey. Global TM-score, global C*α* RMSD and local loop RMSD are reported for each case. These comparisons show that MSACLR captures experimentally observed, spatially localized conformational changes.

For ABL1 (PDB 1IEP), AF-Cluster, BioEmu and random MSA subsampling yielded global TM-scores of 0.91–0.92, yet their activation-loop RMSDs ranged from 14.24 to 14.89 Å, compared with 3.09 Å for the MSACLR-selected prediction (Figure 6 and Supplementary Figure 4). For Aurora kinase A (AURKA, PDB 1OL5), the loop RMSD was 1.27 Å for the MSACLR-selected prediction, 3.37 Å for BioEmu and 13.89–15.49 Å across the other two baselines. One or more baselines also yielded low local RMSDs for AURKA 2J4Z (1.27–2.37 Å) and the three heat shock protein 90*α* (HSP90AA1) reference structures (0.96–1.94 Å) (Supplementary Figure 4). Together with the domain-motion examples, these results show that predictions generated from MSACLR-selected subMSAs can capture both large-scale domain rearrangements and localized loop conformations.

### 1.5 Computational cost

Encoding a subMSA with MSACLR was consistently faster than predicting its structure with ColabFold on a single NVIDIA A100 GPU. Across subMSA depths of 4–128, encoding required 0.46–0.82 s for dihydrofolate reductase (FolA, 159 residues), 1.90–2.74 s for the transporter subunit BtuC (324 residues) and 6.06–7.72 s for the chaperonin GroEL (524 residues), compared with 7.50–7.70 s, 14.60–15.33 s and 28.30–29.07 s, respectively, for ColabFold (Supplementary Table 6). Increasing subMSA depth from 4 to 128 increased encoder time by 1.78-fold for folA, 1.44-fold for btuC and 1.27-fold for groEL, whereas ColabFold time changed by less than 3% for each protein.

The search itself did not require AlphaFold predictions: MAP-Elites computed descriptors from MSACLR embeddings and fitness from each subMSA, and ColabFold was applied only to the final archive elites. Nevertheless, repeated encoding of candidates made MAP-Elites the principal wall-clock cost, requiring 54.1 h for FolA, 143.3 h for BtuC and 127.9 h for GroEL; subsequent ColabFold prediction required 3.1, 1.2 and 10.7 h, respectively (Supplementary Table 5). Total MSACLR times were therefore 57.2–144.5 h for approximately 300–500 full-atom conformations. By comparison, AF-Cluster required 0.9–3.5 h for approximately 180–420 full-atom models, random MSA subsampling required 13.6–19.9 h for 1,000 full-atom models, and BioEmu required 2.8–21.6 h for 10,000 backbone-only conformations. Despite this cost, MSACLR achieves broader effective conformational-space coverage than the comparator methods.

### 1.6 Ablation analysis

To assess the contribution of the learned representation, we replaced the full MSACLR encoder with either an MSA Transformer [37] embedding or the Stage 1 encoder while holding the sampling algorithm, descriptor construction and target set fixed. Without pLDDT filtering, median occupancy was 4.98% for MSACLR, 3.69% for MSA Transformer and 4.49% for Stage 1 (Supplementary Figure 5a and Supplementary Table 7). The paired median advantage was +1.20 percentage points over MSA Transformer (MSACLR higher for 26/29 targets; *P* = 1.9 × 10^−6^) and +0.59 over Stage 1 (20/29; *P* = 0.071). Thus, the approximately 35% relative increase over MSA Transformer was significant, whereas the approximately 11% increase over Stage 1 was not significant without confidence filtering.

After restricting the analysis to structures with pLDDT > 70, atpA retained no structures and was excluded (*n* = 28). Median occupancy was 3.29% for MSACLR, 2.67% for MSA Transformer and 3.08% for Stage 1 (Supplementary Figure 5b and Supplementary Table 7). MSACLR exceeded MSA Transformer by a paired median of +0.80 percentage points (24/28 targets; *P* = 9.7 × 10^−5^) and Stage 1 by +0.30 percentage points (20/28; *P* = 0.008). The persistence of these differences after confidence filtering supports a contribution from the learned MSACLR representation beyond the tested MSA Transformer baseline and provides direct evidence that Stage 2 fine-tuning increased occupancy among higher-confidence predictions.

## 2 Discussion

Predicting alternative protein conformations requires strategies that can explore structural diversity while preserving structural validity. Here we developed MSACLR to address this challenge through representation-guided exploration of MSAs. MSACLR learns an embedding that associates MSA variation with differences in predicted structure. Coupling this representation to MAP-Elites enables the selection of diverse subMSAs before the more expensive structure-prediction step. Across the 29-protein benchmark, this approach increased coverage within the evaluated structural projection and generated more conformational clusters that passed geometric quality filters. The case studies further showed recovery of experimental conformations involving local rearrangements, domain motions and fold switching.

The central contribution of MSACLR is a learned representation for navigating the combinatorial space of subMSAs. Random subsampling and sequence clustering provide useful ways to perturb evolutionary information, but their selection criteria do not directly describe the structural consequences of those perturbations. MSACLR instead uses structure-derived supervision to organize subMSAs according to their associated predictions. This converts MSA composition from an input to be perturbed into a search space that can be explored using a learned structural descriptor. Conceptually, MSACLR connects structure-aware contrastive learning, as exemplified by S-PLM [38], with the broader use of learned models to guide search, illustrated by EvoPlay in protein engineering [39] and AlphaEvolve in algorithmic discovery [40]. Its distinguishing feature is the use of a conformation-associated subMSA representation to guide quality-diversity search before structure prediction.

The two-stage training strategy connects structural information across protein families with conformational differences within individual proteins. Pretraining establishes representations associated with broad structural relationships, whereas fine-tuning introduces supervision at the level of alternative predicted conformations. The ablation results support contributions from both stages. Relative to the tested MSA Transformer baseline, the full representation increased median conformational-space occupancy, while Stage 2 provided an additional improvement over the pretrained encoder.

MSACLR shares a guiding principle with our previous work, AF-ClaSeq: MSA selection should reflect conformational preferences that are not fully captured by sequence similarity alone. While AF-ClaSeq identifies state-associated sequences through structure-guided voting, MSACLR learns conformation-associated subMSA representations to guide combinatorial exploration; both approaches use structural associations to inform selection beyond sequence-based clustering, as used in AF-Cluster.

Several limitations constrain the interpretation of these results. First, MSACLR learns from predicted structural labels, and its embedding therefore reflects conformations accessible to the prediction pipeline used to generate those labels. It may inherit biases in the underlying predictor, confidence filters and clustering procedure. Second, structural diversity and geometric validity do not establish thermodynamic relevance. The frequency with which a state appears among selected predictions should not be interpreted as its physical population, because sampling is driven by embedding coverage and sequence-based selection. Third, the benchmark comprises 29 proteins with known alternative conformations. This provides experimentally grounded reference states but cannot establish performance across the full range of protein families or structural transitions. Generalization should therefore be assessed using larger, rigorously separated test sets.

Overall, MSACLR provides a framework for connecting learned MSA representations with quality-diversity search to guide protein conformational exploration. Its results support the value of selecting structurally informative sequence subsets before structure prediction. Broader validation and further improvements in search efficiency could extend the applicability of this framework to sequence-to-ensemble modelling.

## 3 Methods

### 3.1 Stage 1: pretraining with AFDB cluster dataset

#### 3.1.1 AFDB cluster filtering and MSA construction

We curated protein cluster data from the AlphaFold Database (AFDB) [31] Clusters using a systematic multi-criteria filtering pipeline. Clusters were retained only if they satisfied all of the following criteria: (i) cluster size ≥ 10 members; (ii) both the representative structure pLDDT score [41] (`repPlddt`) and the average pLDDT score of structures in the Foldseek cluster (`avgPlddt`) were ≥ 90; and (iii) both the representative protein length (`repLen`) and the average sequence length of proteins in the cluster (`avgLen`) were ≤ 500 residues. These criteria were used to enrich for compact, well-structured domains while excluding sparsely populated or low-confidence clusters. For each cluster passing these filters, we retained the representative protein and subsampled up to five non-representative members. This procedure reduced redundancy while maintaining balanced coverage across clusters. After filtering and subsampling, the dataset comprised 33,445 unique clusters and 200,670 unique proteins.

To construct MSAs for these proteins, we used MMseqs2-GPU [42] to search for homologous sequences, yielding 175,722 A3M files. We then applied additional filtering criteria to ensure quality and computational efficiency: (i) query sequence length ≤ 256 residues; (ii) at least 100 sequences per MSA; and (iii) clusters containing at least two valid members. The final Stage 1 training dataset consisted of 24,352 clusters and 118,387 unique proteins, which were used for contrastive pretraining.

#### 3.1.2 Stage 1 contrastive pretraining

MSACLR is inspired by the SimCLR [43] framework, adapting contrastive representation learning from images to MSAs. The objective of Stage 1 is to learn MSA embeddings aligned with structural clusters from AFDB. Let *C*_*n*_ denote the MSA pool corresponding to AFDB cluster n. From each cluster *C*_*n*_, we randomly sampled two MSAs, 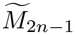 and 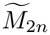, which form a positive pair. MSAs drawn from different AFDB clusters were treated as negatives.

Each MSA was encoded using a LoRA-adapted [32] Evoformer [4] module, producing both MSA representations and pair representations. These representations were separately pooled and concatenated into a feature vector. A nonlinear projector *g*(·) then mapped each feature vector into a 256-dimensional contrastive latent vector *z*_*i*_. The model was trained using the normalized temperature-scaled cross-entropy loss:

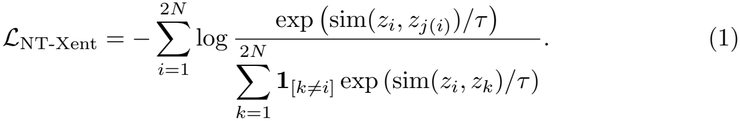

Here, *z*_*j*(*i*)_ denotes the positive counterpart of *z*_*i*_, sim(·,·) denotes cosine similarity and *τ* is the temperature parameter. This objective encourages embeddings from the same structural cluster to be close while separating embeddings from different clusters. The complete pretraining procedure, including MSA retrieval, Evoformer encoding, representation pooling and projection, and contrastive optimization, is summarized in Supplementary Algorithm 1.

For Stage 1, each MSA was encoded using the Evoformer module from OpenFold [6], with `max_msa_clusters = 168` and `crop size` set to 256. The encoded features were passed through an MLP projector with hidden dimension 1,024 and output dimension 256. To improve training efficiency, LoRA was applied with rank *r* = 16 and *α* = 32, targeting the Evoformer attention modules (`linear_z`, `linear_q`, `linear_k` and `linear_v`). The model was optimized using AdamW [44] with learning rate 1.0 × 10^−4^ and weight decay 1.0 × 10^−4^. A cosine learning-rate scheduler with 1,000 warm-up steps was used over 10,000 total training steps. The batch size was 1,024 and the contrastive temperature was set to *T* = 0.07.

### 3.2 Stage 2: fine-tuning with generated subMSA–structure dataset

#### 3.2.1 Generated subMSA–structure dataset

To generate training data for Stage 2 of MSACLR, we selected 3,056 proteins and constructed subMSAs from the full MSA of each protein. Multiple subMSAs, each containing eight sequences, were sampled and submitted to ColabFold for structure prediction. Predicted structures with pLDDT scores below 70 were discarded to ensure structural quality.

The remaining models were clustered using Foldseek [33] `easy-cluster` with the following parameters:

-c 0.9 --alignment-type 1 --tmscore-threshold 0.85 --exact-tmscore 1

Based on the clustering results, only proteins with at least eight structural clusters, each containing at least four distinct structural members, were retained. After filtering, this procedure yielded 1,019 proteins.

For supervised contrastive learning, these structural clusters provided labels for their corresponding subMSAs. To further expand the dataset, we applied BLOSUM62-guided [45] substitution during fine-tuning. Specifically, for each subMSA, 6% of aligned non-query positions were randomly selected, and the original residues were replaced by sampling one of the top two candidate substitutions ranked by the BLOSUM62 matrix. Each subMSA was augmented on the fly 15 times, ensuring at least 64 subMSAs per structural cluster and a minimum of eight structural clusters per protein. Augmented subMSAs were treated as positive samples with respect to their original subMSAs.

#### 3.2.2 Stage 2 supervised contrastive fine-tuning

In Stage 2, MSACLR was fine-tuned to make embeddings discriminative for different predicted structural states of the same protein. The pretrained MSA encoder was initialized from Stage 1 and kept frozen during fine-tuning; only the projector was updated. SubMSAs were labelled according to the structural clusters of their predicted models. Within each protein, subMSAs sharing the same structural label were treated as positives, whereas subMSAs assigned to different structural labels were treated as negatives.

Let I denote the index set of subMSAs in a batch. For each anchor *i* ∈ *I*, let *P*(*i*) denote the set of indices of all other subMSAs in the batch that share the same structural label as *i*. The supervised contrastive loss [46] is defined as:

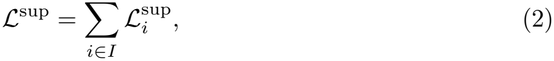

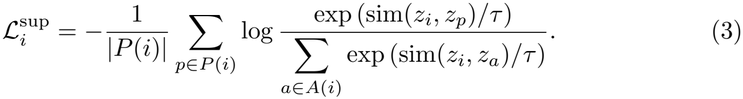

Here, z_*i*_ is the embedding of anchor *i, A*(*i*) denotes all indices in the batch excluding *i*, sim(·,·) denotes cosine similarity and *τ* is the temperature parameter.

The full supervised fine-tuning procedure, including structural-cluster sampling, subMSA augmentation and supervised contrastive optimization, is provided in Supplementary Algorithm 2.

For Stage 2 fine-tuning, subMSAs were processed by the Evoformer encoder with `max_msa_clusters = 10` and `crop size` set to 268. The encoder was initialized from the Stage 1 pretrained weights and kept frozen. Only the MLP projector, with hidden dimension 1,024 and 256-dimensional output, was updated. The model was optimized using AdamW with learning rate 5.0 × 10^−5^ and weight decay 1.0 × 10^−4^. A cosine learning-rate scheduler with 2,500 warm-up steps was used over 25,000 total training steps. The batch size was 512 and the supervised contrastive temperature was set to *T* = 0.07.

### 3.3 MSACLR-guided MAP-Elites sampling

We used MAP-Elites [28] to perform quality-diversity search over the combinatorial subMSA space. The complete MSACLR-guided MAP-Elites workflow is summarized in Supplementary Algorithm 6. In MAP-Elites, each candidate solution *x* is evaluated by a fitness function *f*(*x*) and assigned to a niche through a feature descriptor *b*(*x*). Each niche stores the best-performing candidate identified so far, resulting in an archive of diverse solutions rather than a single global optimum. In our setting, *x* represents a subMSA sampled from the full MSA of a target protein, and the search space consists of all possible subMSAs constructed from available homologous sequences.

For each target protein, we first initialized the MSACLR feature space by randomly sampling 5,000 candidate subMSAs from the full MSA and embedding them with the fine-tuned MSACLR model. Principal component analysis was then applied to these embeddings, and the first two principal components were used as the two-dimensional feature descriptor for MAP-Elites,

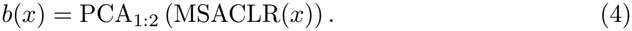

The minimum and maximum values along PC1 and PC2 were estimated from the 5,000 initial candidates, expanded by a 5% margin and discretized into a 32 × 32 grid [47]. Each grid cell defines a niche in MSACLR space and stores at most one elite subMSA.

The fitness of each candidate was defined as

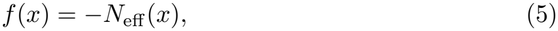

where *N*_eff_ quantifies sequence diversity in an MSA and was used as a proxy for evolutionary information available for structure prediction. Because fitness was defined as the negative of *N*_eff_, lower fitness values correspond to higher sequence diversity. The objective was therefore to identify high-*N*_eff_ subMSAs distributed across diverse regions of the learned MSACLR space rather than optimizing sequence diversity in a single region.

The archive was initialized using the same randomly sampled subMSAs. Each candidate was projected into the PC1–PC2 feature space, assigned to a grid cell according to *b*(*x*), and evaluated by *N*_eff_. If the assigned cell was empty, the candidate was stored as the elite of that niche. If the cell was already occupied, the candidate replaced the current elite only if it had a higher *N*_eff_. After initialization, new candidates were generated by selecting existing elites from the archive and mutating their sequence composition. Mutation was performed by replacing sequences in the selected subMSA with alternative homologous sequences from the full MSA while keeping the query sequence fixed.

Each mutated candidate was embedded by MSACLR, projected into the same PCA space, assigned to a grid cell and evaluated with the same local replacement rule:

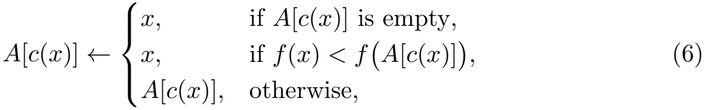

where A denotes the archive and *c*(*x*) denotes the grid cell assigned to candidate *x*. Sampling was repeated until archive coverage reached a plateau, defined as a negligible increase in the fraction of occupied grid cells over additional iterations. Elite subMSAs from occupied niches were then selected for ColabFold structure prediction.

### 3.4 Evaluation metrics

To assess the performance of MSACLR-guided sampling, we compared it with three complementary conformational sampling approaches: AF-Cluster, random MSA subsampling, and BioEmu. All methods were evaluated on the same benchmark proteins using a unified structure prediction and evaluation pipeline. Detailed inference parameters for each approach are provided in Supplementary Tables 1–4.

AF-Cluster and random MSA subsampling were performed according to their respective sampling procedures, followed by ColabFold structure prediction. BioEmu-generated conformational ensembles were obtained using the specified sampling configuration. To ensure consistent structural quality across methods, all generated models were subjected to Ramachandran Z-score filtering before downstream conformational analysis. We considered two quality thresholds, |*Z*| ≤ 2 and |*Z*| ≤ 3, corresponding to stringent and relaxed filtering criteria, respectively.

#### 3.4.1 Structural cluster count

As an initial measure of conformational diversity, we counted the number of structurally distinct conformational clusters generated for each target. Predicted structures passing the corresponding Ramachandran Z-score filter were clustered with Foldseek using a TM-score threshold of 0.9. Structures assigned to the same cluster were considered conformationally equivalent. The number of resulting clusters was recorded for each target and method. For replicated methods, the cluster count was averaged across replicates. This metric quantifies how many structurally distinguishable and geometrically acceptable conformational groups are generated by each method. Because cluster count alone does not measure the spatial extent of conformational-space exploration, it was interpreted together with conformational-space occupancy and inter-cluster structural diversity.

#### 3.4.2 Conformational-space occupancy

To quantify the spatial extent of conformational exploration, we measured conformational-space occupancy in a common low-dimensional structural space. For each target, all predicted structures that passed the Ramachandran Z-score filter were represented by structural coordinates and projected onto a two-dimensional principal component analysis (PCA) space. PCA was fitted once per target using the union of structures passing the permissive quality filter, |*Z*| ≤ 3.0, thereby defining a fixed reference conformational space shared by all methods. Structures generated by each method were then projected onto this same PCA space.

The two-dimensional PCA space was discretized into a 64 × 64 grid. For each method, conformational-space occupancy was defined as the fraction of grid cells containing at least one quality-filtered predicted structure:

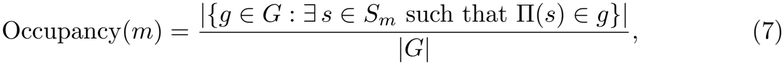

where *G* denotes the set of grid cells, *S*_*m*_ denotes the quality-filtered structures generated by method m, and Π(*s*) denotes the PCA projection of structure *s*. This metric captures the breadth of conformational-space exploration independently of the structural clustering threshold. It was interpreted together with cluster count and inter-cluster TM-score, because high occupancy indicates broad spatial exploration, whereas cluster count and inter-cluster distance quantify the number and structural separation of recovered conformational groups.

#### 3.4.3 Inter-cluster structural diversity

Because cluster count does not quantify how different the recovered clusters are from one another, we measured structural diversity among cluster representatives. For each target and method, we computed pairwise TM-scores between all valid cluster representatives and summarized them by the median inter-cluster TM-score:

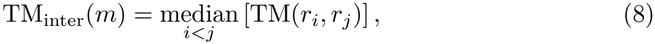

where *r*_*i*_ and *r*_*j*_ are representatives of two different structural clusters generated by method m. Lower median inter-cluster TM-scores indicate greater structural separation among recovered clusters. This metric was computed only for cases with at least two valid clusters after Ramachandran Z-score filtering. Cases with zero or one valid cluster were excluded from the boxplot distribution and marked as crosses above the corresponding method. For replicated methods, values were averaged across valid replicates only.

#### 3.4.4 Recovery of experimentally observed conformations

To assess whether predicted ensembles recovered known experimental conformational states, we computed best-structure TM-score coverage against experimental references. Let *P* denote the set of all target–crystal pairs in the benchmark. A target–crystal pair was considered recovered if at least one predicted structure achieved a TM-score of at least 0.8 to the corresponding crystal structure:

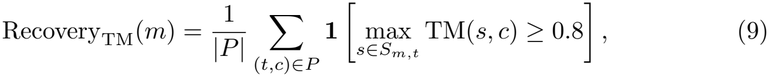

where *S*_*m,t*_ denotes the set of predicted structures generated by method m for target *t*, and *c* denotes an experimentally resolved crystal structure. The denominator was fixed as the total number of target–crystal pairs across the benchmark to ensure consistent comparison across methods and quality filters.

#### 3.4.5 Local loop recovery

To evaluate recovery of localized conformational changes, we performed a loop-focused analysis on 11 targets with well-characterized flexible regions, including nine kinases, dihydrofolate reductase and HSP90AA1. For each predicted structure, the backbone RMSD of the target loop was calculated against each available crystal structure after global protein alignment using MDAnalysis [48]. Loop boundaries were defined separately for each target based on known flexible or activation-loop regions. A target–crystal pair was considered locally recovered if at least one predicted structure achieved a loop backbone RMSD of 4 Å or lower. This metric complements global TM-score analysis by testing whether each method can recover biologically relevant local rearrangements that may be masked by high global structural similarity.

## Supplementary information

Supplementary information accompanies this manuscript and includes supplementary figures, tables and algorithms.

## Acknowledgements

We acknowledge the Ohio Supercomputer Center for providing computational resources.

## Declarations

### Funding

This work was supported by the funding from the National Institutes of Health (NIH) under the Award No R01GM141394 and from the National Science Foundation (NSF) under the Award No CHE-2402592.

### Conflict of interest/Competing interests

The authors declare no competing interests.

### Ethics approval and consent to participate

Not applicable

### Consent for publication

Not applicable

### Data availability

The processed datasets, benchmark datasets, predicted protein structures and source data supporting the findings of this study will be made publicly available upon publication. Private access is available to editors and reviewers during peer review.

### Materials availability

Not applicable

### Code availability

The source code for MSACLR is publicly available at https://github.com/jzhanghzau/MSACLR

### Author contribution

X.C. and J.Z. conceptualized the work. J.Z. and E.X. performed research and analyzed data. J.Z. and X.C. led the writing of the manuscript with contributions from all co-authors.

## Notes

### Competing Interest Statement

The authors have declared no competing interest.

