## Supplementary files for "Learning conformation-sensitive MSA representations for protein ensemble prediction"

*Corresponding author(s). E-mail(s): cheng.1302@osu.edu;
Contributing authors: zhang.15176@osu.edu; xing.244@osu.edu;

### Contents



| | | |
|---|---|---|
| **1** | **List of Supplementary Figures** | **3** |
| **2** | **List of Algorithms** | **11** |
| **3** | **List of Supplementary Tables** | **15** |

### 1 List of Supplementary Figures

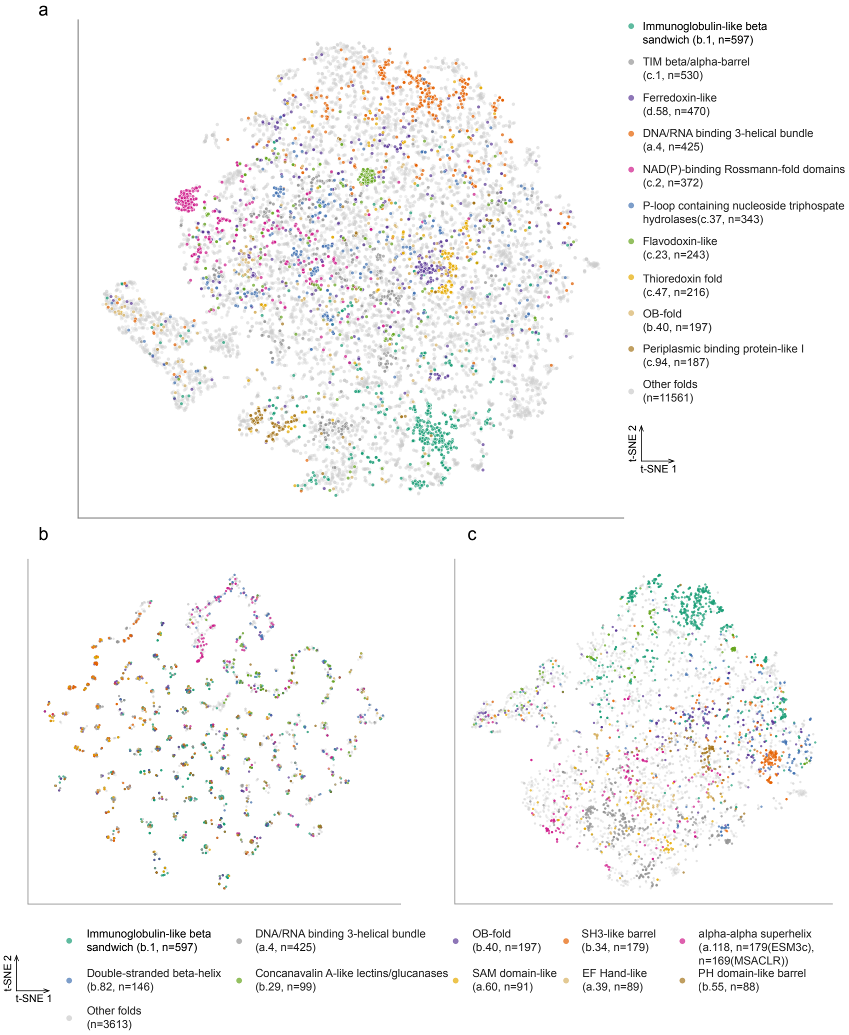


**Supplementary Figure 1.** SCOPe dataset Mapping. t-SNE visualizations of protein embeddings showing structural fold distribution. a, Pretrained MSACLR embeddings separate proteins into distinct clusters corresponding to the top 10 folds in the SCOPe dataset. b, Embeddings from the ESM-C (6B) single-sequence model applied to proteins from the top 10 folds within SCOPe classes a and b show poor separation, indicating that single-sequence embeddings fail to capture fold-level information. c, MSACLR embeddings, trained on MSAs, reveal clear clustering of proteins from these top 10 folds, highlighting that MSA-based models capture structural fold information more effectively than single-sequence embeddings.

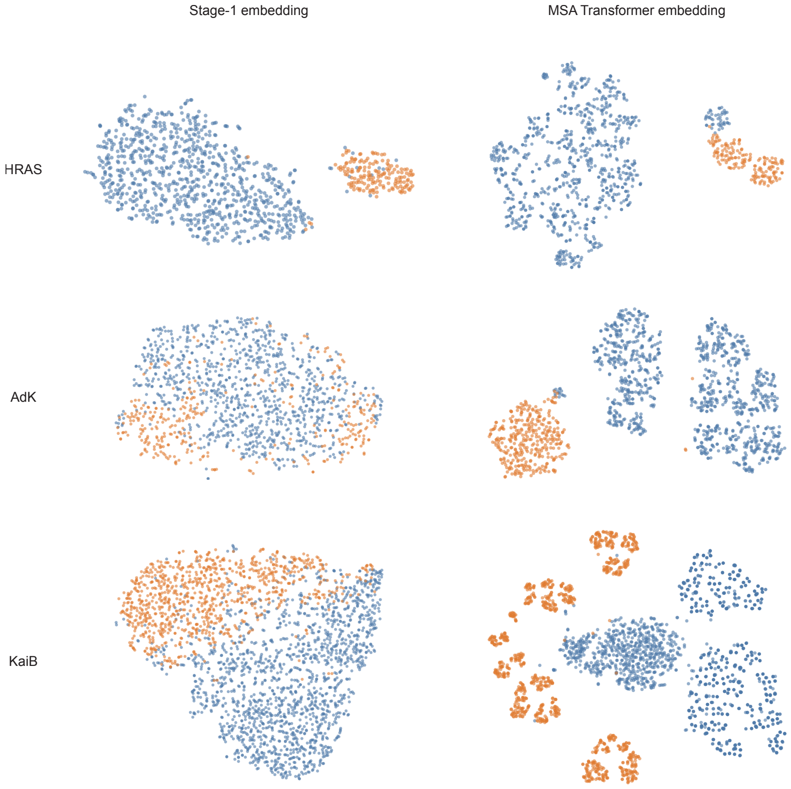


**Supplementary Figure 2.** Comparison of subMSA embeddings for HRAS, AdK and KaiB. The left and right columns show projections of Stage 1 MSACLR and MSA Transformer embeddings, respectively. Each point represents a subMSA and is colored by the predicted conformational state, as in Fig. 2. In the Stage 1 projection, subMSAs associated with the open and closed states of AdK overlap extensively. In the MSA Transformer projections, the two HRAS states show some local mixing, and subMSAs assigned to the same state form several distinct groups, particularly for AdK and KaiB. In the Stage 2 projections (Figure 2), the two AdK states are more clearly separated than in Stage 1, and subMSAs of the same predicted state generally occupy more cohesive regions than in the MSA Transformer projections.

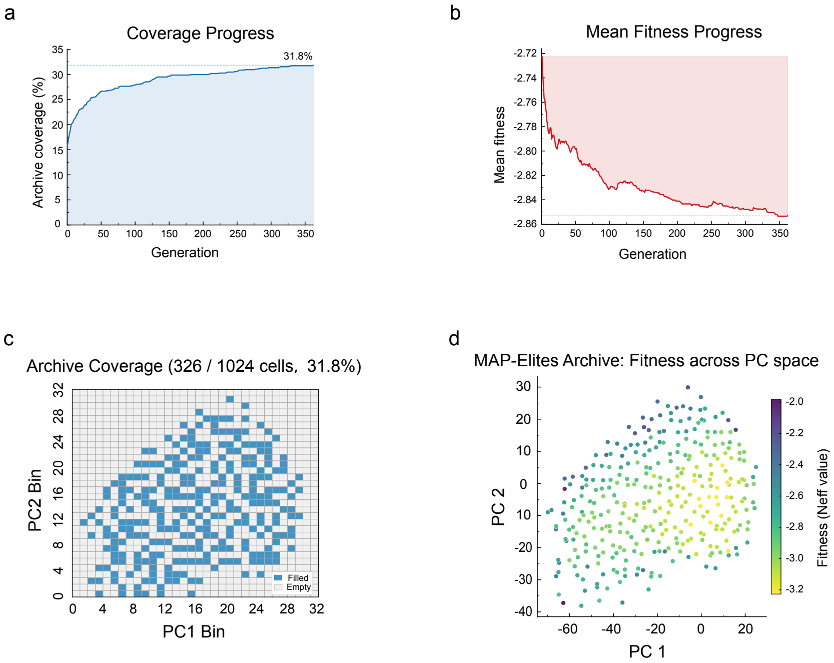


**Supplementary Figure 3.** Representative MAP-Elites sampling process for CaM replicate 1. a, Archive coverage over generations during MAP-Elites sampling in the two-dimensional PC space of MSACLR embeddings. Coverage increases rapidly during the early generations before reaching a plateau at 326 of 1024 occupied cells (31.8% archive coverage). b, Mean fitness of elites generated at each generation. Fitness is defined as $f(x)=Neff(x)$, where lower values indicate subMSAs with higher sequence diversity. c, Final archive occupancy map for CALM1 replicate 1 in the MSACLR embedding PC space. Blue cells indicate occupied bins, while grey cells indicate empty bins. d, Final MAP-Elites archive for CALM1 replicate 1 projected onto the first two principal components of the MSACLR embedding space, with each elite colored by its fitness value.

#### ABL1

| | AFcluster | BioEmu | MSAsubsample |
|---|---|---|---|
| 1IEP | 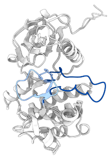 TM-score: 0.91<br>RMSD: 4.97 Å<br>LoopRMSD: 14.86 Å | 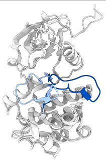 TM-score: 0.91<br>RMSD: 4.80 Å<br>LoopRMSD: 14.24 Å | 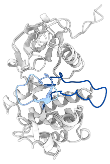 TM-score: 0.92<br>RMSD: 4.92 Å<br>LoopRMSD: 14.89 Å |
| 2F4J | 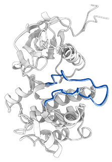 TM-score: 0.97<br>RMSD: 1.54 Å<br>LoopRMSD: 0.96 Å | 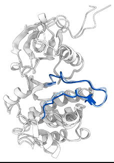 TM-score: 0.96<br>RMSD: 1.46 Å<br>LoopRMSD: 0.94 Å | 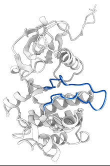 TM-score: 0.98<br>RMSD: 1.17 Å<br>LoopRMSD: 0.81 Å |

#### AURKA

| | AFcluster | BioEmu | MSAsubsample |
|---|---|---|---|
| 2J4Z | 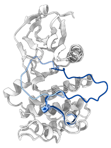 TM-score: 0.93<br>RMSD: 5.09 Å<br>LoopRMSD: 15.49 Å | 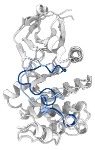 TM-score: 0.96<br>RMSD: 1.47 Å<br>LoopRMSD: 3.37 Å | 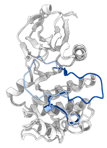 TM-score: 0.94<br>RMSD: 4.59 Å<br>LoopRMSD: 13.89 Å |
| 1OL5 | 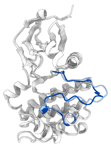 TM-score: 0.98<br>RMSD: 0.97 Å<br>LoopRMSD: 2.37 Å | 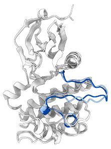 TM-score: 0.98<br>RMSD: 0.87 Å<br>LoopRMSD: 1.52 Å | 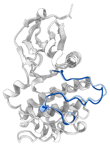 TM-score: 0.99<br>RMSD: 0.66 Å<br>LoopRMSD: 1.27 Å |

# 1GF1R

| | AFcluster | BioEmu | MSAsubsample |
| --- | --- | --- | --- |
| 1K3A | 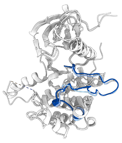 TM-score: 0.94<br>RMSD: 2.36 Å<br>LoopRMSD: 2.46 Å | 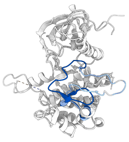 TM-score: 0.94<br>RMSD: 3.77 Å<br>LoopRMSD: 11.48 Å | 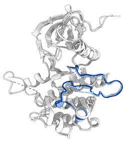 TM-score: 0.98<br>RMSD: 1.19 Å<br>LoopRMSD: 2.46 Å |
| 1P4O | 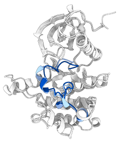 TM-score: 0.97<br>RMSD: 1.49 Å<br>LoopRMSD: 2.32 Å | 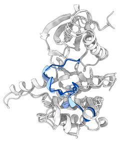 TM-score: 0.95<br>RMSD: 1.74 Å<br>LoopRMSD: 2.31 Å | 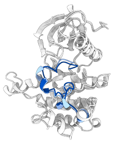 TM-score: 0.97<br>RMSD: 1.46 Å<br>LoopRMSD: 2.16 Å |

### HSP90AA1

| | AFcluster | BioEmu | MSAsubsample |
| --- | --- | --- | --- |
| 1BYQ | 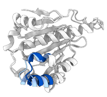 TM-score: 0.96<br>RMSD: 1.19 Å<br>LoopRMSD: 1.94 Å | 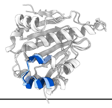 TM-score: 0.95<br>RMSD: 1.32 Å<br>LoopRMSD: 1.44 Å | 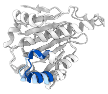 TM-score: 0.96<br>RMSD: 1.13 Å<br>LoopRMSD: 1.73 Å |
| 3HHU | 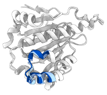 TM-score: 0.98<br>RMSD: 0.95 Å<br>LoopRMSD: 1.08 Å | 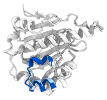 TM-score: 0.97<br>RMSD: 1.08 Å<br>LoopRMSD: 1.16 Å | 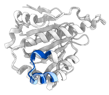 TM-score: 0.98<br>RMSD: 0.94 Å<br>LoopRMSD: 0.96 Å |
| 8AGI | 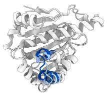 TM-score: 0.94<br>RMSD: 1.46 Å<br>LoopRMSD: 1.78 Å | 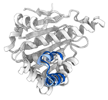 TM-score: 0.96<br>RMSD: 1.18 Å<br>LoopRMSD: 1.24 Å | 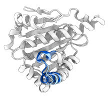 TM-score: 0.97<br>RMSD: 1.04 Å<br>LoopRMSD: 1.17 Å |

MAPK14

| | AFcluster | BioEmu | MSAsubsample |
| --- | --- | --- | --- |
| 3NNX | 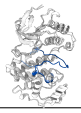 TM-score: 0.96<br>RMSD: 2.58 Å<br>LoopRMSD: 10.41 Å | 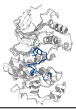 TM-score: 0.98<br>RMSD: 1.27 Å<br>LoopRMSD: 3.86 Å | 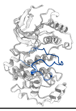 TM-score: 0.97<br>RMSD: 2.31 Å<br>LoopRMSD: 9.61 Å |
| 1A9U | 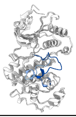 TM-score: 0.95<br>RMSD: 2.39 Å<br>LoopRMSD: 6.93 Å | 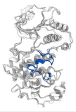 TM-score: 0.97<br>RMSD: 1.47 Å<br>LoopRMSD: 3.88 Å | 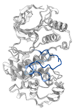 TM-score: 0.95<br>RMSD: 2.56 Å<br>LoopRMSD: 6.63 Å |
| 3PY3 | 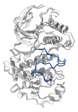 TM-score: 0.97<br>RMSD: 1.17 Å<br>LoopRMSD: 1.47 Å | 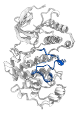 TM-score: 0.97<br>RMSD: 1.20 Å<br>LoopRMSD: 2.53 Å | 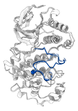 TM-score: 0.98<br>RMSD: 1.12 Å<br>LoopRMSD: 1.93 Å |

**Supplementary Figure 4. Performance of alternative conformational sampling methods on challenging local conformational states.** Structural comparisons of AFcluster, BioEmu and MSA subsampling for the ABL1, AURKA, IGF1R, HSP90AA1 and MAPK14 cases examined in Fig. 6. Rows represent experimentally determined conformational states, identified by their PDB codes, and columns represent the three sampling methods. In each panel, the best-matching predicted structure is superimposed on the corresponding crystal structure. Predicted local regions are shown in dark blue, experimental local regions in light blue, and the remaining protein regions in grey. Global TM-score, global $C\alpha$ RMSD and local loop RMSD are reported for each comparison, illustrating the method- and state-dependent recovery of localized conformational rearrangements.

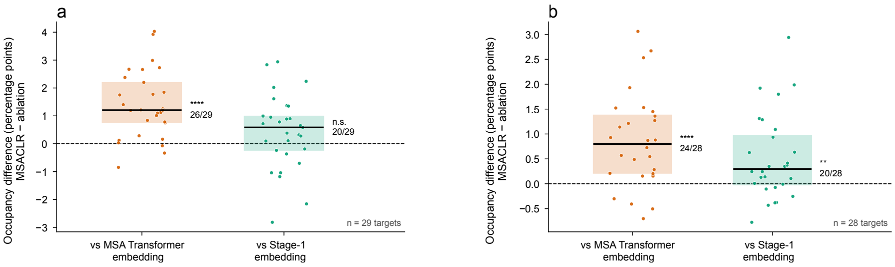


**Supplementary Figure 5. Conformational-space occupancy of MSACLR relative to two embedding ablations.** Each point is one target; the value is the difference in the percentage of occupied cells on a shared per-target $64 \times 64$ PCA grid, MSACLR minus the ablation, so points above the dashed line favour MSACLR. Boxes span the interquartile range and the horizontal bar is the median. (a) All predicted structures. (b) Structures with pLDDT $> 70$ only; atpA is excluded because it retains no structure above that threshold, giving $n = 28$. Significance is a two-sided paired Wilcoxon signed-rank test over targets, Holm-corrected across the two comparisons within each panel; the fraction below each label is the number of targets on which MSACLR is higher. ****P $< 0.0001$, ***P $< 0.001$, **P $< 0.01$, *P $< 0.05$, n.s. not significant.

### 2 List of Algorithms

**Algorithm 1** MSACLR pre-training with LoRA-adapted Evoformer.

**Require:** batch size $N$, temperature $\tau$, Evoformer $f$, LoRA rank $r$ and scaling $\alpha$, target attention modules $\mathcal{M}$, pooling operator $p$ (Alg. 4), projection operator $g$ (Alg. 3), genetic-database search $q$

### inject low-rank adapters into $\mathcal{M}$; freeze all base parameters<br>
$f_{\text{LoRA}} \leftarrow \text{I\small NJECT\normalsize LoRA}(f, r, \alpha, \mathcal{M})$<br>
freeze $f$; $\theta_{\text{train}} \leftarrow \{\Delta W \in f_{\text{LoRA}}\} \cup \theta_g$<br>
**for** sampled minibatch $\{c_k\}_{k=1}^{N}$ **do** ▷ *each $c_k$ is an AFDB cluster*<br>
$\quad$ **for** all $k \in \{1, \ldots, N\}$ **do**<br>
$\qquad$ # stochastic augmentation: draw two sequences from the same cluster<br>
$\qquad$ sample $s_{2k-1}, s_{2k} \sim c_k$<br>
$\qquad$ $m_{2k-1} = q(s_{2k-1}); \quad m_{2k} = q(s_{2k})$ ▷ *MSA retrieval*<br>
$\qquad$ # MSA and pair representations via LoRA-adapted Evoformer<br>
$\qquad$ $u_{2k-1}, v_{2k-1} = f_{\text{LoRA}}(m_{2k-1})$<br>
$\qquad$ $u_{2k}, v_{2k} = f_{\text{LoRA}}(m_{2k})$<br>
$\qquad$ # adaptive spatial pooling of MSA ($u$) and pair ($v$) representations<br>
$\qquad$ $\tilde{u}_{2k-1} = p(u_{2k-1}); \quad \tilde{v}_{2k-1} = p(v_{2k-1})$<br>
$\qquad$ $\tilde{u}_{2k} = p(u_{2k}); \quad \tilde{v}_{2k} = p(v_{2k})$<br>
$\qquad$ # projection of concatenated pooled representations<br>
$\qquad$ $z_{2k-1} = g(\tilde{u}_{2k-1} \oplus \tilde{v}_{2k-1})$ ▷ $\in \mathbb{R}^{256}$<br>
$\qquad$ $z_{2k} = g(\tilde{u}_{2k} \oplus \tilde{v}_{2k})$<br>
$\quad$ **end for**<br>
$\quad$ **for** all $i \in \{1, \ldots, 2N\}$ and $j \in \{1, \ldots, 2N\}$ **do**<br>
$\qquad$ $s_{i,j} = z_i^\top z_j \,/\, \big(\|z_i\| \, \|z_j\|\big)$ ▷ *pairwise cosine similarity*<br>
$\quad$ **end for**<br>
$\quad$ define $\ell(i,j) = -\log \dfrac{\exp(s_{i,j}/\tau)}{\sum_{k=1}^{2N} \mathbf{1}_{[k \neq i]} \exp(s_{i,k}/\tau)}$<br>
$\quad$ $\mathcal{L}_{\text{NT-Xent}} = \dfrac{1}{2N} \sum_{k=1}^{N} \big[\ell(2k-1, 2k) + \ell(2k, 2k-1)\big]$<br>
$\quad$ update $\theta_{\text{train}}$ to minimise $\mathcal{L}_{\text{NT-Xent}}$<br>
**end for**<br>
**return** $f_{\text{LoRA}}(\cdot), p(\cdot), g(\cdot)$

**Algorithm 2** MSACLR fine-tuning with supervised contrastive learning.

**Require:** clusters per batch $K$, members per cluster $M{=}4$, temperature $\tau$, pre-trained $f_{\mathrm{LoRA}}$ (from Alg. 1), pooling $p$ (Alg. 4), projection $g$ (Alg. 3), genetic-database search $q$, labelled conformation clusters $\mathcal{C}$

### freeze entire encoder including LoRA adapters; only projector is trainable<br>
freeze $f_{\mathrm{LoRA}}$ and $p$; $\quad \theta_{\mathrm{train}} \leftarrow \theta_g$<br>
**for** sampled minibatch $\{(c_k, y_k)\}_{k=1}^{K}$ **do** $\triangleright$ *$y_k$: conformation cluster label*<br>
$\quad$ **for** all $k \in \{1, \ldots, K\}$ **do**<br>
$\quad\quad$ sample $M$ sequences $\{s_k^{(j)}\}_{j=1}^{M}$ from cluster $c_k$<br>
$\quad\quad$ **for** all $j \in \{1, \ldots, M\}$ **do**<br>
$\quad\quad\quad$ $m_k^{(j)} = q\left(s_k^{(j)}\right)$ $\triangleright$ *MSA retrieval*<br>
$\quad\quad\quad$ $u_k^{(j)}, v_k^{(j)} = f_{\mathrm{LoRA}}\left(m_k^{(j)}\right)$ $\triangleright$ *frozen Evoformer*<br>
$\quad\quad\quad$ $z_k^{(j)} = g\left(p\left(u_k^{(j)}\right) \oplus p\left(v_k^{(j)}\right)\right)$ $\triangleright$ *trainable projection*<br>
$\quad\quad$ **end for**<br>
$\quad$ **end for**<br>
$\quad$ collect $\mathbf{Z} = \{z_k^{(j)}\}$, $\quad \mathbf{Y} = \{y_k \text{ repeated } M \text{ times}\}$ $\triangleright$ $|\mathbf{Z}| = KM$<br>
$\quad$ # supervised contrastive loss with explicit cluster labels<br>
$\quad$ for each anchor $i$, define positive set $\mathcal{P}(i) = \{j \neq i : Y_j = Y_i\}$<br>
$\quad$ $\mathcal{L}_{\mathrm{SupCon}} = -\dfrac{1}{|\mathbf{Z}|} \sum_i \dfrac{1}{|\mathcal{P}(i)|} \sum_{j \in \mathcal{P}(i)} \log \dfrac{\exp\left(z_i^\top z_j / \tau\right)}{\sum\limits_{k \neq i} \exp\left(z_i^\top z_k / \tau\right)}$<br>
$\quad$ update $\theta_g$ to minimise $\mathcal{L}_{\mathrm{SupCon}}$<br>
**end for**<br>
**return** fine-tuned $f_{\mathrm{LoRA}}(\cdot)$, $p(\cdot)$, $g(\cdot)$

**Algorithm 3** Projection operator $g$.

**Require:** $x \in \mathbb{R}^d$, hidden dimension $d_{\mathrm{mlp}}$

$h_1 = \mathrm{Linear}(x)$<br>
$h_2 = \mathrm{BatchNorm1d}(h_1)$<br>
$h_3 = \mathrm{ReLU}(h_2)$<br>
$h_4 = \mathrm{Linear}(h_3)$<br>
$h_5 = \mathrm{BatchNorm1d}(h_4)$<br>
$h_6 = \mathrm{ReLU}(h_5)$<br>
$h_7 = \mathrm{Linear}(h_6)$<br>
$h_8 = \mathrm{BatchNorm1d}(h_7, \textit{affine}{=}\mathrm{False})$ $\triangleright$ *no learnable scale/shift on final layer*<br>
**return** $h_8 \in \mathbb{R}^{256}$

**Algorithm 4** Pooling operator $p$ (applied identically to MSA and pair representations).

**Require:** 3-D representation $X \in \mathbb{R}^{L_1 \times L_2 \times d}$, target spatial size $d_p$<br>
### reorder to channel-first layout for 2-D pooling<br>
$\hat{X} = \text{Permute}(X)$ $\triangleright\ \mathbb{R}^{d \times L_1 \times L_2}$<br>
$\tilde{X} = \text{AdaptiveAvgPool2d}\left(\hat{X},\ d_p \times d_p\right)$ $\triangleright\ \mathbb{R}^{d \times d_p \times d_p}$<br>
**return** $\text{Flatten}(\tilde{X}) \in \mathbb{R}^{d \cdot d_p^2}$

**Algorithm 5** Reference PCA projection and search-bound estimation.

**Require:** full MSA $\mathcal{M} = (r_0, r_1, \ldots, r_N)$, where $r_0$ is the query; trained MSACLR encoder $h$ (from Alg. 2); number of reference samples $N_{\text{ref}}$; subMSA depth $K$; PCA dimension $d_{\text{PC}} = 2$; fractional bounds margin $\delta \in [0, 1]$<br>
### generate reference embeddings from random subMSAs<br>
**for** $i = 1$ **to** $N_{\text{ref}}$ **do**<br>
 $I^{(i)} \leftarrow \text{SampleWithoutReplacement}(\{1, \ldots, N\}, K - 1)$<br>
 $X^{(i)} \leftarrow \text{StackRows}\big(r_0, \{r_j : j \in I^{(i)}\}\big)$<br>
 $e^{(i)} \leftarrow h(X^{(i)})$<br>
**end for**<br>
### fit a low-dimensional PCA coordinate system<br>
$\pi \leftarrow \text{PCA.fit}\left(\{e^{(i)}\}_{i=1}^{N_{\text{ref}}}, d_{\text{PC}}\right)$<br>
$C^{(i)} \leftarrow \pi(e^{(i)})$ for all $i$<br>
### estimate rectangular bounds from the reference coordinates<br>
**for** $d = 1$ **to** $d_{\text{PC}}$ **do**<br>
 $R_d \leftarrow \max_i C_d^{(i)} - \min_i C_d^{(i)}$<br>
 $\ell_d \leftarrow \min_i C_d^{(i)} - \delta R_d$<br>
 $u_d \leftarrow \max_i C_d^{(i)} + \delta R_d$<br>
**end for**<br>
**return** fitted PCA transform $\pi$ and bounds $\{[\ell_d, u_d]\}_{d=1}^{d_{\text{PC}}}$

**Algorithm 6** Evo module: MAP-Elites sampling of subMSAs in the MSACLR PCA space.

**Require:** input sequence $s$; full MSA $\mathcal{M} = (r_0, r_1, \ldots, r_N)$, where $r_0 = s$; trained MSACLR embedding function $h$ (from Alg. 2); fitted PCA transform $\pi$ and archive region $\Omega = [\ell_1, u_1] \times [\ell_2, u_2]$ (from Alg. 5); bins per PCA axis $B$; subMSA depth $K$; mutation scale $\sigma$; fitness function $-N_{\text{eff}}$; number of generations $G$; structure predictor $\varphi$

```
# initialise a $B \times B$ MAP-Elites archive over the PC1–PC2 region
$\mathcal{A}[b_1, b_2] \leftarrow \varnothing$  for all $b_1, b_2 \in \{1, \ldots, B\}$    ▷ each occupied cell stores sequence indices and fitness
for $g = 1$ to $G$ do
    # generate a candidate set of sequence indices
    if $\mathcal{A}$ contains no occupied cells then
        $I' \leftarrow \text{SampleWithoutReplacement}(\{1, \ldots, N\}, K - 1)$    ▷ select non-query sequences from the MSA
    else
        $I \leftarrow \text{SampleParent}(\mathcal{A})$    ▷ sequence indices stored in an occupied cell
        $I' \leftarrow \text{MutateIndices}(I, \sigma, N)$    ▷ mutate the selected sequence indices
    end if
    # construct and encode the candidate subMSA
    $X' \leftarrow \text{StackRows}\big(r_0, \{r_j : j \in I'\}\big)$    ▷ prepend the query sequence
    $e' \leftarrow h(X')$    ▷ MSACLR embedding
    # project the embedding and determine its archive niche
    $(c_1, c_2) \leftarrow \pi(e')$    ▷ coordinates along PC1 and PC2
    $b \leftarrow \text{NicheIndex}\big((c_1, c_2); \Omega, B\big)$    ▷ map to one of the $B \times B$ archive cells
    # evaluate the candidate subMSA
    $\eta \leftarrow N_{\text{eff}}(X')$    ▷ compute the fitness of the candidate
    # retain the higher-fitness candidate within each niche
    if $\mathcal{A}[b]$ is empty or $\eta < \mathcal{A}[b].\text{fitness}$ then
        $\mathcal{A}[b] \leftarrow (\text{sequence\_indices} = I', \text{fitness} = \eta)$    ▷ insert or replace the niche entry
    end if
end for
# reconstruct one retained subMSA from each occupied niche
$\mathcal{S} \leftarrow \big\{\text{StackRows}\big(r_0, \{r_j : j \in \mathcal{A}[b].\text{sequence\_indices}\}\big) : b \in \text{OccupiedCells}(\mathcal{A})\big\}$
# predict a structure from each retained subMSA
$\mathcal{P} \leftarrow \{\varphi(X) : X \in \mathcal{S}\}$
return $\mathcal{P}$    ▷ predicted structures from occupied archive cells
```

### 3 List of Supplementary Tables

**Table 1**: Inference parameters for MSACLR conformational sampling.

| Parameter | Value | Description |
| --- | --- | --- |
| *Feature space calibration* | | |
| Reference samples $N_{\text{ref}}$ | 5,000 | Random subMSAs for PCA fitting |
| PCA components $d_{\text{PC}}$ | 2 | MSACLR Space 1 and Space 2 |
| Bounds margin $\delta$ | 15% | Padding added to observed PCA bounds |
| *MAP-Elites optimisation* | | |
| Generations $G$ | 500 | Evolutionary iterations |
| Feature grid bins $B$ | 32 | $32 \times 32 = 1{,}024$ niches |
| Mutation std $\sigma$ | 3.0 | Gaussian perturbation of MSA index vectors |
| SubMSA size $K$ | 7 | Sequences per subMSA (excl. query sequence) |
| *Fitness function (*$N_{\text{eff}}$*)* | | |
| Similarity threshold $\theta$ | 0.8 | Sequence identity cut-off |
| Normalisation | $\sqrt{L}$ | $L$: MSA alignment length |
| Query gap handling | Omitted | Query-gapped positions excluded |
| Symmetry | Symmetric | Pairwise similarity matrix |
| *Structure prediction (ColabFold)* | | |
| `--num-models` | 1 | Number of AlphaFold2 model per MSA |
| `--random-seed` | 42 | Random seed for reproducibility |

**Table 2**: Inference parameters for AFcluster.

| **Parameter** | **Value** | **Description** |
| --- | --- | --- |
| *MSA clustering* | | |
| DBSCAN parameters | Default | Default AFcluster settings |
| *Structure prediction (ColabFold)* | | |
| `--num-models` | 1 | Number of AlphaFold models per MSA |
| `--random-seed` | 42 | Random seed for reproducibility |

**Table 3**: Inference parameters for MSA subsampling.

| Parameter | Value | Description |
| --- | --- | --- |
| *Subsampling Configuration* | | |
| `--max-msa` levels | `8:16`, `16:32`, `32:64`, `64:128`<br>`128:256`, `256:512`, `512:1024`, `512:5120` | Paired:extra sequence depth levels |
| Random seeds per level | 125 (seeds 0–124) | Independent subsampling draws per level |
| Total predictions | 1,000 | 8 levels $\times$ 125 seeds |
| *Structure Prediction (ColabFold)* | | |
| `--num-models` | 1 | Number of AlphaFold models per subsampled MSA |

**Table 4**: Inference parameters for BioEmu.

| Parameter | Value | Description |
| --- | --- | --- |
| *Model* | | |
| Model version | BioEmu v1.1 | Diffusion-based conformation sampler (`microsoft/bioemu`) |
| *Sampling* | | |
| `--num_samples` | 10,000 | Number of conformations generated per protein |

**Table 5**: Wall-clock inference time (Nvidia A100 80G) for four conformation-sampling methods on three proteins spanning a range of sequence lengths. MSACLR and AFcluster times are decomposed into two sequential phases. BioEmu generates backbone coordinates only; all other methods use ColabFold (AlphaFold2) and produce full-atom models.

| **Method** | **Phase** | **Structure type** | **# Conformations** | **folA** (159 aa) | **btuC** (324 aa) | **groEL** (524 aa) |
| --- | --- | --- | --- | --- | --- | --- |
| | subMSA generation (MAP-Elites) | — | — | 54.1 h | 143.3 h | 127.9 h |
| **MSACLR (ours)** | ColabFold prediction | Full-atom | ~300–500 | 3.1 h | 1.2 h | 10.7 h |
| | *Total* | | ~300–500 | 57.2 h | 144.5 h | 138.6 h |
| **BioEmu** | Diffusion sampling | Backbone | 10,000 | 2.8 h | 9.6 h | 21.6 h |
| | DBSCAN clustering | — | — | <5 min | <5 min | <5 min |
| **AFcluster** | ColabFold prediction | Full-atom | ~180–420 | 1.1 h | 0.9 h | 3.5 h |
| | *Total* | | ~180–420 | 1.1 h | 0.9 h | 3.5 h |
| **MSA subsampling** | ColabFold prediction | Full-atom | 1,000 | 13.6 h | 13.7 h | 19.9 h |

**Table 6**: Single-sample inference time (Nvidia A100 80G) as a function of sub-MSA size, for the MSACLR encoder and for ColabFold (AlphaFold2) structure prediction, on three proteins spanning a range of sequence lengths. All times are in seconds.

| **sub-MSA size** | **folA** (159 aa) | | **btuC** (324 aa) | | **groEL** (524 aa) | |
| --- | --- | --- | --- | --- | --- | --- |
| (# rows) | MSACLR | ColabFold | MSACLR | ColabFold | MSACLR | ColabFold |
| 4 | 0.46 | 7.50 | 1.90 | 14.60 | 6.06 | 28.30 |
| 8 | 0.47 | 7.53 | 1.92 | 14.77 | 6.11 | 28.30 |
| 16 | 0.49 | 7.60 | 1.97 | 14.83 | 6.19 | 28.37 |
| 32 | 0.54 | 7.70 | 2.08 | 15.13 | 6.42 | 28.47 |
| 64 | 0.62 | 7.70 | 2.30 | 15.33 | 6.85 | 28.77 |
| 128 | 0.82 | 7.67 | 2.74 | 15.27 | 7.72 | 29.07 |

**Table 7**: Conformational-space occupancy of MSACLR against two embedding ablations across 29 targets. Structures from all methods are projected onto a shared two-dimensional PCA space per target and discretised on a $64 \times 64$ grid; occupancy is the percentage of the 4096 cells that contain at least one structure. Every target is seen by all three methods, so the design is paired and $\Delta$ is the median per-target difference in percentage points, MSACLR minus the ablation. Under the pLDDT filter, atpA retains no structure above the threshold and is dropped, giving $n = 28$. $P$ from a two-sided paired Wilcoxon signed-rank test over targets, Holm-corrected across the two comparisons within each filter setting. $^{****}P < 0.0001$, $^{***}P < 0.001$, $^{**}P < 0.01$, $^{*}P < 0.05$, n.s. not significant.

| **Filter** | **Ablation** | **Median occupancy** (%) | | **Median** $\Delta$ | **MSACLR** | $P$ |
| --- | --- | --- | --- | --- | --- | --- |
| | | MSACLR | ablation | (p.p.) | higher in | |
| No pLDDT filter | MSA Transformer | 4.98 | 3.69 | +1.20 | 26/29 | $1.9 \times 10^{-6}$ **** |
| ($n = 29$) | Stage-1 | 4.98 | 4.49 | +0.59 | 20/29 | 0.071 n.s. |
| pLDDT $> 70$ | MSA Transformer | 3.29 | 2.67 | +0.80 | 24/28 | $9.7 \times 10^{-5}$ **** |
| ($n = 28$) | Stage-1 | 3.29 | 3.08 | +0.30 | 20/28 | 0.008 ** |

**Table 8**: Number of conformational clusters recovered per target (Foldseek clustering of the predicted ensemble). Higher is better. All 29 targets are evaluated by every method, so the comparison is paired by target; $P$ is a two-sided Wilcoxon signed-rank test of MSACLR against each other method, Holm-corrected across the three comparisons within each cutoff. Targets where a method returned no usable structures are scored as zero rather than excluded. $^{****}P < 0.0001$, $^{***}P < 0.001$, $^{**}P < 0.01$, $^{*}P < 0.05$.

| **ramaZ** | **Comparison** | **Median** $\Delta$ | **MSACLR better** | $P$ |
| --- | --- | --- | --- | --- |
| $\leq 2.0$ | vs BioEmu | +21.7 | 29/29 | $7.7 \times 10^{-6****}$ |
| | vs AF-Cluster | +8 | 22/29 | $0.008^{**}$ |
| | vs MSA subsampling | +13 | 23/29 | $0.009^{**}$ |
| $\leq 3.0$ | vs BioEmu | +12.7 | 17/29 | 0.565 |
| | vs AF-Cluster | +11.7 | 19/29 | 0.132 |
| | vs MSA subsampling | +33.7 | 27/29 | $9.5 \times 10^{-5****}$ |

**Table 9**: Median pairwise TM-score between conformational clusters per target. Lower is better: a value of 1.0 means the clusters are indistinguishable, i.e. the method produced no conformational diversity. Targets where a method produced no structures or a single cluster are imputed as 1.0. All 29 targets are evaluated by every method, so the comparison is paired by target; $P$ is a two-sided Wilcoxon signed-rank test of MSACLR against each other method, Holm-corrected across the three comparisons within each cutoff. Targets where a method returned no usable structures are scored as TM = 1.0 rather than excluded. $^{****}P < 0.0001$, $^{***}P < 0.001$, $^{**}P < 0.01$, $^{*}P < 0.05$.

| **ramaZ** | **Comparison** | **Median** $\Delta$ | **MSACLR better** | $P$ |
| --- | --- | ---: | ---: | ---: |
| $\leq 2.0$ | vs BioEmu | $-0.183$ | 26/29 | $1.9 \times 10^{-5****}$ |
| | vs AF-Cluster | $-0.00365$ | 16/29 | 0.393 |
| | vs MSA subsampling | $-0.0385$ | 24/29 | $2.5 \times 10^{-4***}$ |
| $\leq 3.0$ | vs BioEmu | $-0.15$ | 24/29 | $1.8 \times 10^{-4***}$ |
| | vs AF-Cluster | $+0.0145$ | 13/29 | 0.369 |
| | vs MSA subsampling | $-0.0533$ | 25/29 | $1.8 \times 10^{-4***}$ |

**Table 10**: Percentage of a shared per-target $64 \times 64$ PCA grid occupied by at least one predicted structure. Higher is better. All 29 targets are evaluated by every method, so the comparison is paired by target; $P$ is a two-sided Wilcoxon signed-rank test of MSACLR against each other method, Holm-corrected across the three comparisons within each cutoff. Targets where a method returned no usable structures are scored as zero rather than excluded. $^{****}P < 0.0001$, $^{***}P < 0.001$, $^{**}P < 0.01$, $^{*}P < 0.05$.

| **ramaZ** | **Comparison** | **Median** $\Delta$ | **MSACLR better** | $P$ |
| --- | --- | ---: | ---: | ---: |
| $\leq 2.0$ | vs BioEmu | $+4.88$ | 27/29 | $2.3 \times 10^{-5****}$ |
| | vs AF-Cluster | $+4.93$ | 28/29 | $2.2 \times 10^{-8****}$ |
| | vs MSA subsampling | $+2.98$ | 23/29 | $3.6 \times 10^{-5****}$ |
| $\leq 3.0$ | vs BioEmu | $+1.22$ | 16/29 | 0.733 |
| | vs AF-Cluster | $+5.96$ | 28/29 | $6.3 \times 10^{-6****}$ |
| | vs MSA subsampling | $+4.59$ | 28/29 | $2.1 \times 10^{-7****}$ |

### References
